# Elucidating the role of gene conversion in the evolution of the RNase-based self-incompatibility in plants

**DOI:** 10.64898/2026.12.14.774022

**Authors:** David Sayag, Amit Jangid, Tamar Friedlander

**Affiliations:** The Robert H. Smith Institute of Plant Sciences and Genetics in Agriculture Faculty of Agriculture, The Hebrew University of Jerusalem, P.O. Box 12 Rehovot 7610001, Israel

**Keywords:** self-incompatibility, gene conversion, molecular evolution, population genetics, computer simulations

## Abstract

Self-Incompatibility (SI) is a mechanism acting as a genetic barrier against inbreeding in many flowering plants. The mating preferences of plants employing SI are controlled by the S-haplotype - a cluster of highly polymorphic genes. Although the tight linkage of the S-haplotype genes is essential for its functionality, gene conversion events have been detected there, raising questions about the broader evolutionary significance of gene conversion in this system. It was previously proposed that gene conversion could facilitate the evolutionary emergence of novel mating specificities, thereby increasing population fitness. Other implications attributed to gene conversion included the emergence of self-compatible individuals, capable of self-fertilization and thus producing unfit offspring, and the accelerated diversification of this locus. Yet previous studies examined each potential contribution separately, without assessing the overall impact of gene conversion. Here, we study the overall effect of gene conversion on the evolution of the RNase-based SI using a unique model, enabling an integrative assessment of all its potential roles via stochastic simulations. We find that gene conversion primarily increases the proportion of self-compatible individuals and the population’s genetic diversity, but has a minor effect on the number of mating specificities. Letting the gene conversion rate evolve, we find that populations consistently shifted towards lower rates, suggesting that excessive gene conversion is deleterious. Lastly, we find that the S-haplotypes’ genetic architecture adapts to attenuate the harmful effects of gene conversion. We propose testable predictions of our model that could be validated by the collection and analysis of S-haplotype genomic data.

**Summary:** The self-incompatibility system plants use to prevent inbreeding relies on a highly polymorphic cluster of tightly linked genes that could be disrupted by gene conversion. While the individual effects of gene conversion in this system were known, its overall impact remained unassessed. The authors used computer simulations to model gene conversion integrated into the system’s evolution. The results show that its dominant effect is deleterious: the production of less-fit self-fertilizing individuals. Indeed, findings further show that evolution lowers gene conversion rates. This study is highly relevant to scientists studying genome evolution and plant reproductive systems.

## Introduction

Self-incompatibility (SI) is a genetically controlled mechanism by which hermaphroditic plants reject their own (or genetically related) pollen while accepting pollen from genetically unrelated individuals [1, 2, 3, 4, 5, 6, 7, 8]. The discrimination between self and non-self pollen is controlled by a combination of genes encoded by a highly polymorphic genomic locus called the ‘S-haplotype’ or ‘S-locus’, and expressed either in the female or male reproductive organs of the plant. The self-incompatibility mechanism partitions the population into a few dozen mating specificities, where different specificities are encoded by different sets of alleles. Self/non-self discrimination relies on specific molecular recognition (or lack of) between the female- and male-determinant proteins encoded at the S-haplotype. The self-incompatibility mechanism occasionally breaks down via various mutations, giving rise to ‘self-compatible’ (SC) individuals, allowing self-fertilization. Offspring formed via self-fertilization could suffer from various genetic defects or even be inviable, a phenomenon called ‘inbreeding depression’ [9].

Self-incompatibility mechanisms are commonly classified as relying on either self or non-self recognition [8, 6]. In self-recognition systems, such as those of the Brassicaceae and Papaveraceae, fertilization is enabled by default and is blocked only when the pollen is recognized as self. Recognition is mediated by a receptor-ligand pair unique to each mating specificity: a match between the pollen ligand and the pistil receptor indicates self-pollen and triggers rejection.

In non-self recognition systems, the logic is reversed: fertilization is blocked by default and is enabled only when the pollen is identified as non-self. In the Solanaceae, Rosaceae, Plantaginaceae and Rutaceae families [10, 6], this is implemented by the so-called ‘RNase-based SI mechanism’ [11], named after cytotoxic S-ribonuclease (S-RNase, the female determinant) expressed in the pistil, which arrests the growth of incoming pollen tubes [12]. Pollen can overcome this barrier only if it carries an S-locus F-box (SLF) protein (the male determinant) that specifically mediates the degradation of the female’s S-RNase molecules. Each SLF protein can detoxify only one or a few S-RNase variants. Pollen therefore needs a broad repertoire of various SLFs that collectively match the S-RNases of its many potential mates [13], but none that matches its own S-RNase, which would allow self-fertilization. Because several SLFs jointly determine the pollen’s specificity, this mechanism is also known as the ‘collaborative non-self recognition’ SI [13].

This difference in logic between self and non-self recognition mechanisms also manifests itself in their S-haplotype architectures. While the S-haplotype of self-recognition SI is encoded by only 2-3 genes, the RNase-based non-self recognition mechanism typically has a single RNase and 9-37 paralogous SLF genes per S-haplotype [11]. Accordingly, S-haplotypes in the Brassicaceae, using self-recognition, are compact (e.g., 28-110 kb [14]), while those in the Solanaceae and Rosaceae are up to two orders of magnitude longer: 17.9 Mb in tomato, 14.6 Mb in potato [15] and 0.92-1.87 Mb in apple [16]. The greater length of the RNase-based S-haplotype provides significantly more opportunities for sequence exchange between gene copies, compared to the shorter self-recognition S-haplotype.

The functionality of the SI system depends on S-haplotype allelic combinations, which determine the mating partners of the plant. Thus, gene exchange could shuffle the S-haplotype genes and disrupt the SI mechanism. Consistent with that, several studies have shown that the S-haplotype genes are tightly linked, suggesting that recombination is suppressed at this locus. In Solanaceae, the S-haplotype is located in a sub-centromeric region, in which crossover (homologous) recombination is suppressed [17, 18, 19]. Recombination suppression has also been reported in *Antirrhinum* (snapdragon) [20, 21], and genomic signatures associated with recombination suppression were detected in *Malus* (apple) [16].

Suppressing crossovers, however, does not prevent non-crossover recombination, or gene conversion, which can still occur at the S-locus [22]. In gene conversion, a stretch of sequence is copied in one direction from one DNA copy to the homologous one, but not in the reverse. There is growing evidence that gene conversion occurs at the S-haplotype, thereby allowing SLF transfer between S-haplotypes without crossover. A bioinformatic analysis in *Petunia* reported 36 putative gene conversion events in the S-haplotype SLF genes [15, 13]. These events were more commonly detected in self-compatible S-haplotypes than in self-incompatible ones, suggesting that gene conversion was responsible for self-compatibility in these cases. Additionally, instances of sequence identity between SLF genes from otherwise distinct S-haplotypes also suggest gene conversion. Putative gene conversion events have since been found in further *Petunia* S-haplotypes [23] and in additional species, such as *Solanum* [24], Snapdragon [21], trifoliate orange [25], apple [16], and *Gillenia*, a sister taxon of apple [26].

Despite evidence for sporadic gene conversion events in the S-haplotype, their evolutionary role and effect on the population genetics remained murky, and theoretical models of the self-incompatibility system mostly neglected them [27, 28, 29, 30]. The only exception is the model by Harkness *et al.* [31], which proposed gene conversion as a driving force for the emergence of new mating specificities by expediting the propagation of novel SLF genes into new genetic backgrounds. Kubo *et al.* proposed that gene conversion forms self-compatible mutants that are usually short-lived [15], but could occasionally mutate before their extinction, and potentially lead to the emergence of new mating specificities [6]. An additional effect attributed to gene conversion was the reduction of genetic diversity relative to the null expectation [15]. Although these multiple effects are interrelated, they were often studied separately, and the overall impact of gene conversion on the non-self recognition self-incompatibility system was not consistently assessed. In particular, it remains unclear which of the proposed roles dominates, and whether gene conversion is deleterious or beneficial. This is due to the use of simplified models, which were unable to reproduce all these effects together.

We have previously introduced a novel theoretical framework to study the evolution of the plant collaborative non-self recognition self-incompatibility mechanism [30, 32, 33], inspired by thermodynamic models of gene regulation [34, 35]. This model uniquely incorporates a biophysical representation of molecular recognition between male- and female-type-specifying proteins. An emergent property of this model is the spontaneous self-organization of the population into distinct mating types, as in natural populations, where the number of types emerges naturally, rather than being a preset parameter, as in previous models. Using this framework, we studied the evolutionary trajectories of mating type emergence and decay. This modeling framework crucially relies on the promiscuity of molecular recognition and facilitates many-to-many interactions between the female and male type-specifying proteins, in agreement with empirical evidence [13, 15, 36]. Our model explicitly accounts for mutations that transform self-incompatible genotypes into self-compatible ones, and vice versa. Here, we extend this model to also account for gene conversion of SLF genes between S-haplotypes. The use of population-level stochastic simulations enables the study of population dynamics and, in particular, accounts for the emergence of self-compatible mutants, novel mating specificities, and the population’s genetic diversity within a unified model. All these desired properties render the model highly suitable for quantitatively studying the different effects of genetic conversion, as stated above, in a consistent manner.

Using this extended version of our model, we employ a full stochastic simulation of a population of self-incompatible plants and study the effect of different gene conversion rates on the emergence of self-compatible mutants, the number of distinct mating specificities, and the S-haplotype genetic diversity. Self-incompatible populations can transition to either full self-compatibility or to a mixture combining both mating strategies, depending on the extent of inbreeding depression and interaction promiscuity [33]. In this work, we focus solely on the full self-incompatibility regime, which is obtained under high inbreeding depression. We also assume pollen abundance throughout. We find that the main effects of gene conversion are increases in both the self-compatible population proportion and the S-haplotype genetic diversity. Yet, despite the increase in diversity, the associated effect on the number of mating specificities is only minor. We further study the evolution of the gene conversion rate by adding to the model an evolvable modifier allele that controls the gene conversion rate. We find convergence toward low, though not necessarily zero, gene conversion rates, suggesting that high gene conversion rates are deleterious. Lastly, we analyze means of mitigating the harmful effects of gene conversion. We find that, concomitant with the growth in gene conversion rate, the S-haplotype genetic architecture organizes so that a growing proportion of gene conversion events is neutral.

**Figure 1:**
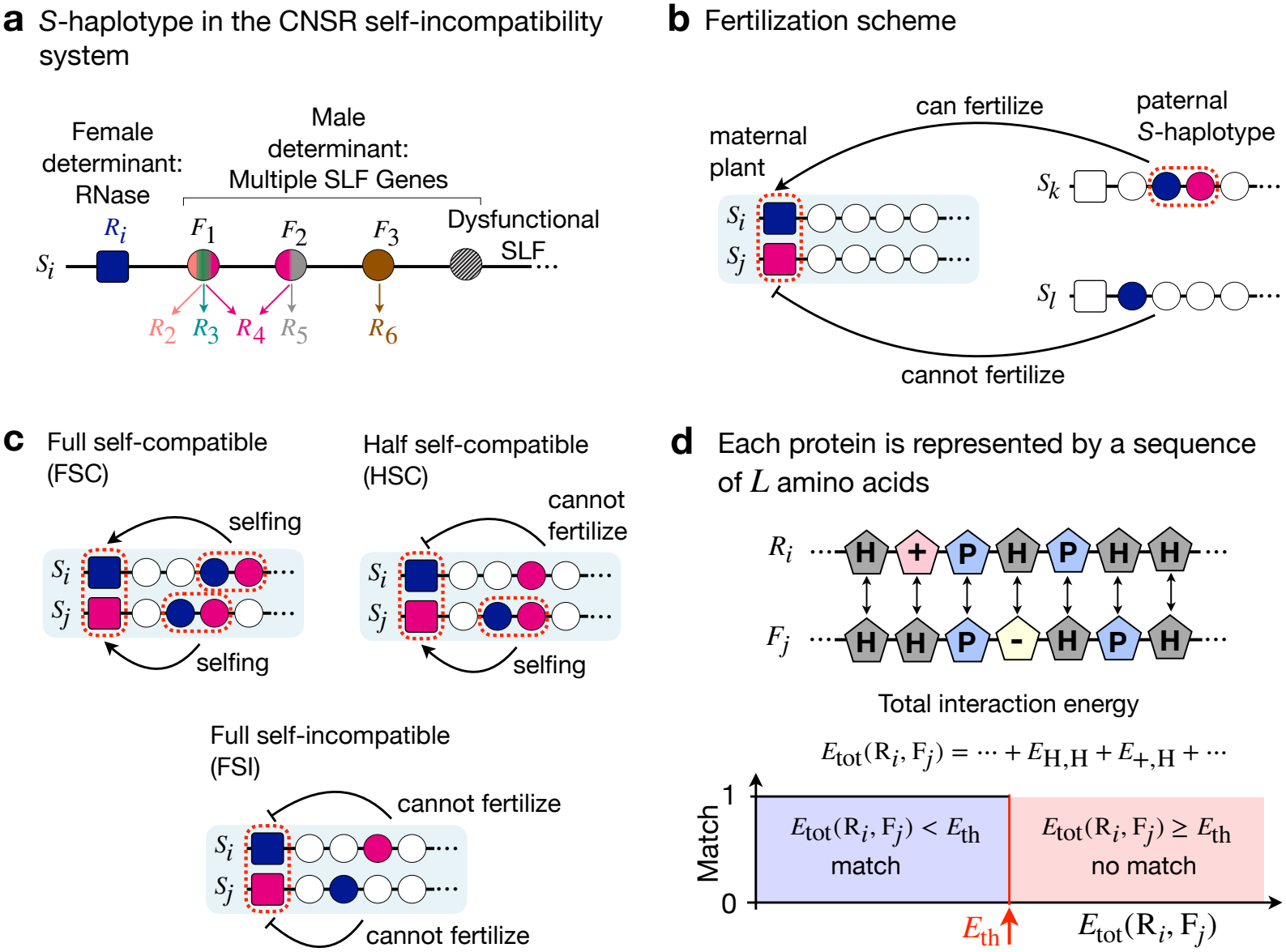
Self-incompatibility in the S-RNase-based mechanism — the collaborative non-self recognition (CNSR) mechanism. **(a)** The S-haplotype includes a single S-RNase gene expressed in the female organs (square) and multiple SLF paralogs expressed in the male organs (circles). An SLF protein can detoxify one or several different S-RNase proteins, but could also detoxify none, in which case it is considered dysfunctional. **(b)** A haploid pollen harboring a particular combination of SLF proteins can successfully fertilize a diploid maternal plant only if it is equipped with the specific SLFs that can detoxify the maternal plant’s two S-RNases (top, encircled SLFs). If the pollen lacks SLFs detoxifying even one of these two S-RNases, it cannot fertilize the maternal plant’s ovules (bottom). **(c)** If none of the S-haplotypes contain SLF genes capable of detoxifying both self S-RNases, both its haploid pollens cannot fertilize its own ovules. Such a plant is called ‘full self-incompatible’ (FSI) - bottom scheme. If both haploid pollens (top left) or exactly one of them (top right) is able to fertilize its own ovules, the plant is termed ‘full self-compatible’ (FSC) or ‘half self-compatible’ (HSC), respectively. **(d)** The protein–protein interaction model: we assume that the total interaction energy between two proteins *R_i_* and *F_j_* is the sum of the pairwise interaction energies between their corresponding amino acids. A pair of RNase and SLF proteins is considered matching (fertilization is enabled) only if this energy is below a threshold value, *E*_th_. Otherwise, if *E* ≥ *E*_th_ they are considered non-matching. If none of the pollen’s SLFs match, fertilization is disabled.

## Results

### The basic model

Here, we use a modified version of our previous model [30]. For completeness, we describe the model in full below. We consider a population of *N* diploid individuals, each composed of two S-haplotypes. Every S-haplotype includes a single RNase (encoding the female specificity) and multiple SLF paralogs (encoding the male specificity) – Fig. 1a. Every diploid individual plays the role of a diploid maternal plant, as well as the donor of two types of haploid pollen carrying either of its two S-haplotypes. A haploid pollen can successfully fertilize a diploid maternal plant only if it is equipped with matching SLF(s) that can successfully detoxify the maternal plant two RNases – Fig. 1b. For simplicity, we construct the model directly in the protein domain. Each of these genes is then represented by a sequence of *L* amino acids, that could belong to either of four biochemical categories: hydrophobic H, neutral polar P, positively charged +, or negatively charged –. This AA sequence represents the protein interaction interface. An RNase-SLF pair is considered matching if the interaction energy between their two interfaces is below a threshold value *E*_th_. This interaction energy between an RNase *R_i_* and SLF *F_j_* is defined as the sum of the pairwise interaction energies between the corresponding amino acids (see Table 2) of these proteins,

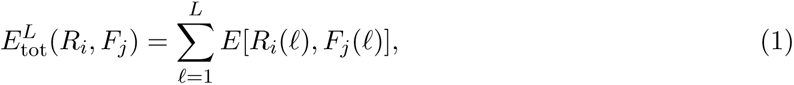

where *R_i_*(*ℓ*)*, F_j_*(*ℓ*) ∈ {H, P, +, −}. If *E^L^*_tot_(*R_i_, F_j_*) *< E*_th_, these proteins are considered matching, namely fertilization of a maternal S-haplotype carrying the RNase *R_i_* by a paternal S-haplotype carrying the SLF *F_j_* is enabled (Fig. 1d). An S-haplotype is termed ‘self-incompatible’ (SI) if it does not contain any SLF that matches its own RNase and ‘self-compatible’ (SC) otherwise. A diploid maternal plant is ‘full self-compatible’ (FSC) if both of its S-haplotypes are SC and match each other, ‘half self-compatible’ (HSC) if exactly one of its S-haplotypes is SC and matches the other, and ‘full self-incompatible’ (FSI) if both S-haplotypes are SI (Fig. 1c). Self-compatible maternal plants can be fertilized by either self or non-self pollen, whereas self-incompatible ones can only be fertilized by non-self pollen.

The population life-cycle is illustrated in Fig. 2. We initialize a population of *N* diploid individuals, constructed as shown in Fig. 1a,d. We assume non-overlapping generations. Every generation, each of the amino acids in each of the proteins can be mutated with probability *µ*. The new values of amino acids chosen to be mutated are randomly drawn from the prior amino acid distribution. Additionally, an SLF could be copied from one S-haplotype onto the same position in the homologous S-haplotype with probability *µ_g_*, mimicking gene conversion (Methods). In each generation, the offspring population is produced one by one from the parental population by repeating the following mating procedure. A diploid individual is selected uniformly at random from the parental population to serve as a maternal parent (see Methods). If the chosen maternal plant is fully self-compatible, it is self-fertilized with probability *α*, and if it is half-self-compatible, it is self-fertilized with probability *α^′^*. We assume here a competitive selfing fertilization model [37], where *α* and *α^′^* correspond to the proportions of compatible self-pollen out of the total pollen received. If self-fertilization did not occur (whether or not the female is self-compatible), the maternal parent is given *k* opportunities to be fertilized by non-self pollen. In each case, a random S-haplotype from the parental population is selected, and its compatibility as the male parent with the maternal parent is tested. If it is found compatible, a diploid offspring is formed by both parents, following Mendelian rules. To represent the waste of ovules by inbreeding depression, an offspring produced via self-fertilization is eliminated with probability *δ*, a parameter representing the inbreeding depression intensity. Hence, every such round can either result in a single offspring or none (due to failure of all fertilization attempts or elimination of an offspring produced via self-fertilization). This procedure is repeated until a population of *N* offspring is formed. The offspring population then replaces the parental one, completing one generation.

We ran stochastic simulations of this model to mimic the evolution of this SI mechanism. Typically, we used the following parameter values: population size *N* = 500, the proportion of offspring produced through self-fertilization that are eliminated *δ* = 0.9, promiscuity parameter *E*_th_ = −6 (equivalent to 50% match between randomly produced S-haplotypes), mutation rate 10*^−^*^4^ per amino acid per generation, *L* = 18 amino acids per protein. Each simulation was typically run for 300,000 generations. The full list of parameter values is provided in Table 1. Because of our choice of a high inbreeding depression, our analysis applies only to the full self-incompatibility mating regime, but not to the full self-compatibility or mixed regimes [33].

### Gene conversion increases the population proportion of self-compatible S-haplotypes

To explore the evolutionary consequences of SLF gene conversion for the functionality of the collaborative non-self recognition self-incompatibility (SI) system, we ran our stochastic simulations with different gene conversion rates *µ_g_* and examined whether, and to what extent, key population-level properties varied with *µ_g_*. As our focus here is the model properties at steady state rather than the dynamics towards that state, we discard the first 50,000 generations of each simulation to avoid dependence on the simulation’s initial conditions. From that time point onward, we recorded the population at each generation across 5 independent simulation runs and analyzed the results.

As gene conversion between homologous S-haplotypes could transfer an SLF gene compatible with the recipient’s RNase, a possible outcome is the emergence of self-compatible S-haplotypes. Gene conversion is not the only source of SC S-haplotypes. They could also emerge via accidental point mutation(s) in the RNase or SLF, causing within S-haplotype compatibility [33].

We began by examining the proportion of self-compatible (SC) S-haplotypes in the population. An S-haplotype is classified as SC if it can detoxify its own RNase. In Fig. 3a, we illustrate distributions of the self-compatible population proportions at steady state, as obtained under different gene conversion rates, compared to a reference distribution in the absence of gene conversion.

We observe that increasing the gene conversion rate increases the mean population proportion of SC S-haplotypes and broadens its distribution. In the complete absence of gene conversion, we find that, on average, 2% of the S-haplotypes are SC. In contrast, with 0.04 gene-conversion events per S-haplotype per generation, the average SC population proportion roughly triples to 6%. Since every extant individual is the outcome of a successful fertilization in the previous generation, at least one of the two homologous S-haplotypes, carrying the genotype of the previous-generation pollen, must contain at least one SLF compatible with the RNase of the other S-haplotype, carrying the genotype of the previous-generation ovule. Given that our model allows promiscuous protein matches, multiple SLFs can be compatible with a given RNase [30]. Thus, the increase in the SC proportion with increasing gene conversion rate is likely due to compatible SLF conversion events.

Next, we assessed the impact of elevated self-compatibility on the population’s reproductive success and specifically compared the reproductive success of the SC and SI S-haplotypes. We expect self-compatibility to affect the plant’s reproductive success as a male and as a female in different ways. As females, self-compatible plants suffer from ovule waste due to inviable offspring produced by self-fertilization. However, as males, they enjoy the advantage of a larger pool of females they could fertilize. We calculated the mean number of offspring per S-haplotype, accounting for their offspring in both male and female roles. Note that the female’s reproductive success depends on the diploid genotype, whereas the male’s depends only on the haploid pollen genotype. Thus, we consider four kinds of S-haplotypes, accounting for both the S-haplotype of interest and its homologue, each of which can be either SI or SC (Methods). See their fitness distributions in Fig. 4, where SC-(SI) and SI-(SC) stand for the SC and the SI S-haplotypes in a Half-SC diploid, respectively. We find that an SI-(SI) (SI S-haplotype paired with another SI) is superior to all others. The reason is the loss of offspring produced via self-fertilization in both FSC and HSC maternal plants due to inbreeding depression. An SC-(SI) (SC S-haplotype paired with an SI one) is second: as a male, it enjoys the benefit of additional reproductive success via self-fertilization, and as a female, it suffers only half the inbreeding depression, compared to a full SC maternal plant.

**Figure 2:**
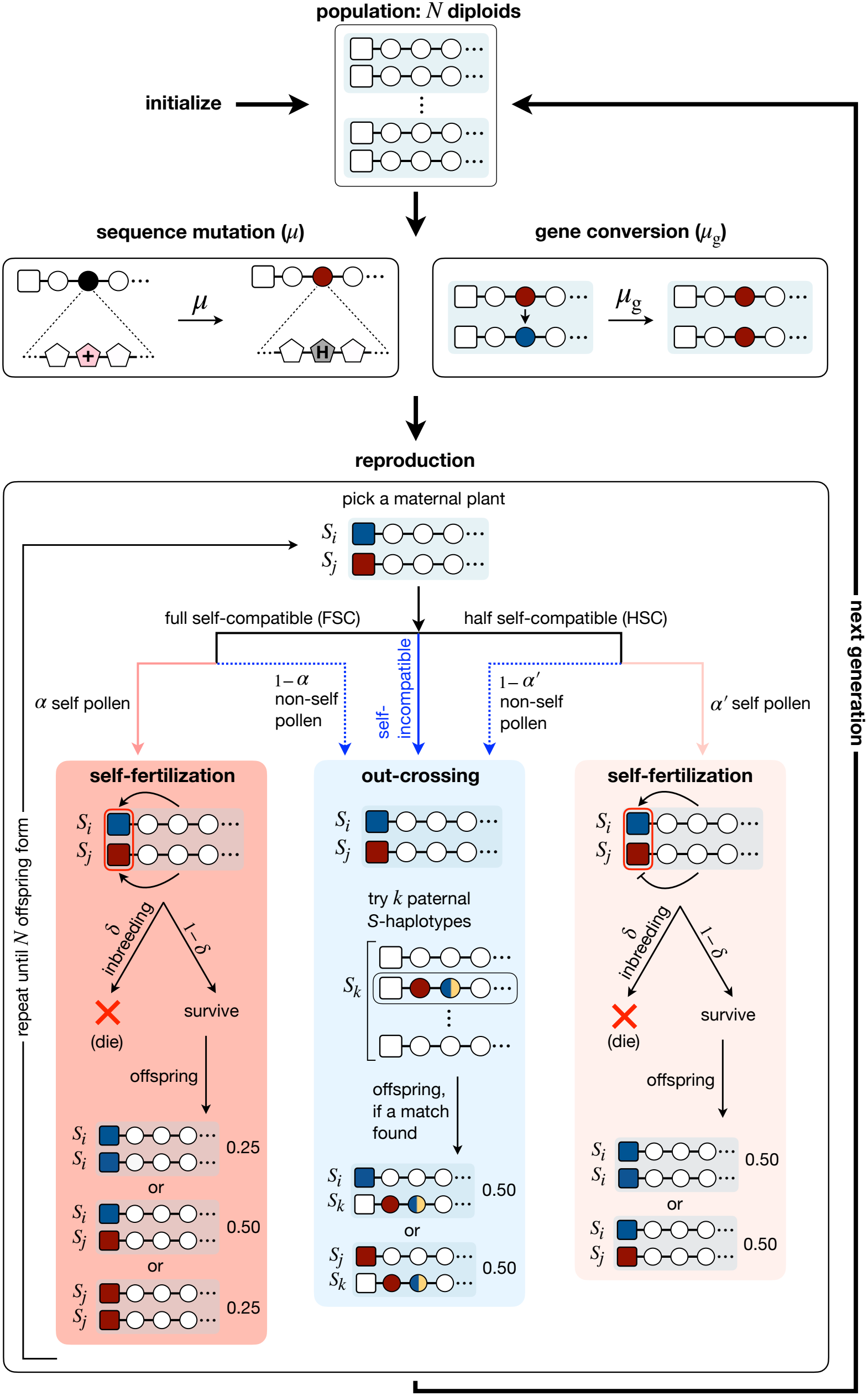
The population life cycle as implemented in a stochastic simulation. The population consists of a fixed number *N* of diploid individuals, each composed of two S-haplotypes, as shown in Fig. 1. Every generation, each of the amino acids in each of the proteins can mutate with probability *µ*, and a randomly chosen SLF gene could be copied from one S-haplotype to the homologous one with probability *µ_g_*. We assume non-overlapping generations. In every generation, maternal plants are picked at random for reproduction. If the chosen female is full or half self-compatible, it can be fertilized by either non-self-pollen or by self-pollen where self-fertilization offspring survive with probability 1 − *δ* relative to offspring formed by non-self fertilization. Alternatively, if the maternal S-haplotype is self-incompatible, only non-self fertilization is possible. Under non-self pollination, the maternal plant is given up to *k* attempts to find a compatible paternal S-haplotype, by randomly picking S-haplotypes from the entire population and testing their compatibility with the female two RNases. Following a successful fertilization, an offspring is produced according to Mendelian rules. Maternal S-haplotype picking and offspring formation are repeated until *N* offspring are formed. The offspring population then replaces the parental population, thereby completing one generation.

From the superiority of an SI S-haplotype originating from a full SI maternal plant, we conclude that self-compatibility is deleterious under the simulation parameters tested. Thus, the population proportion of SC S-haplotypes reflects a balance between their production via either gene conversion or mutation and their removal by natural selection. We use a selection-mutation argument asserting that their population proportion *q* should equal the ratio between their introduction rate *u* and the fitness deficit Δ*f* of a heterozygote carrying a single SC S-haplotype [38], namely 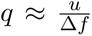. This argument holds to first approximation, assuming that *q <<* 1, *u <<* 1, and back mutations that hit already SC S-haplotypes and turn them into SI are negligible. In Fig. 3b, we plot the mean SC population proportion against the SC production rate, calculated as the product of the GC (gene conversion) rate and the proportion of GC events leading to SC (see Fig. 9a below). We find a linear relation between these variables, as predicted theoretically. The slope of the linear fit is 4.08, implying that Δ*f* ≈ 0.25. Consistent with that, in Fig. 4 below we observe a fitness difference of Δ*f* ≈ 0.32 between the full SI and half SC genotypes, where the latter is the average of the fitness values of SI-(SC) and SC-(SI) S-haplotypes (see Supplementary text).

### Gene conversion increases the population’s genetic diversity

An additional effect of gene conversion could be a change in the population’s genetic diversity, yet its directionality, whether up or down, is unclear. On the one hand, between-haplotype gene transfer could create new genetic combinations that did not exist before, thereby increasing the population’s diversity. On the other hand, gene conversion could revert mutations by copying the unmutated gene copy over the mutated one [15], resulting in an effectively lower mutation rate and lower genetic diversity. Genetic diversity per se is thought to be selected for, as it is a prerequisite for the emergence of new mating specificities [30, 31], which in turn contributes to the population fitness. To assess the overall effect of gene conversion on genetic diversity, we calculated the effective number of distinct S-haplotypes, defined as 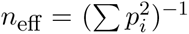, where *p_i_* is the frequency of the *i*-th S-haplotype type in the population [39] (Fig. 5a-b). We observe that the mean effective number of unique S-haplotypes increases nearly linearly and its distribution broadens with the gene conversion rate.

**Figure 3:**
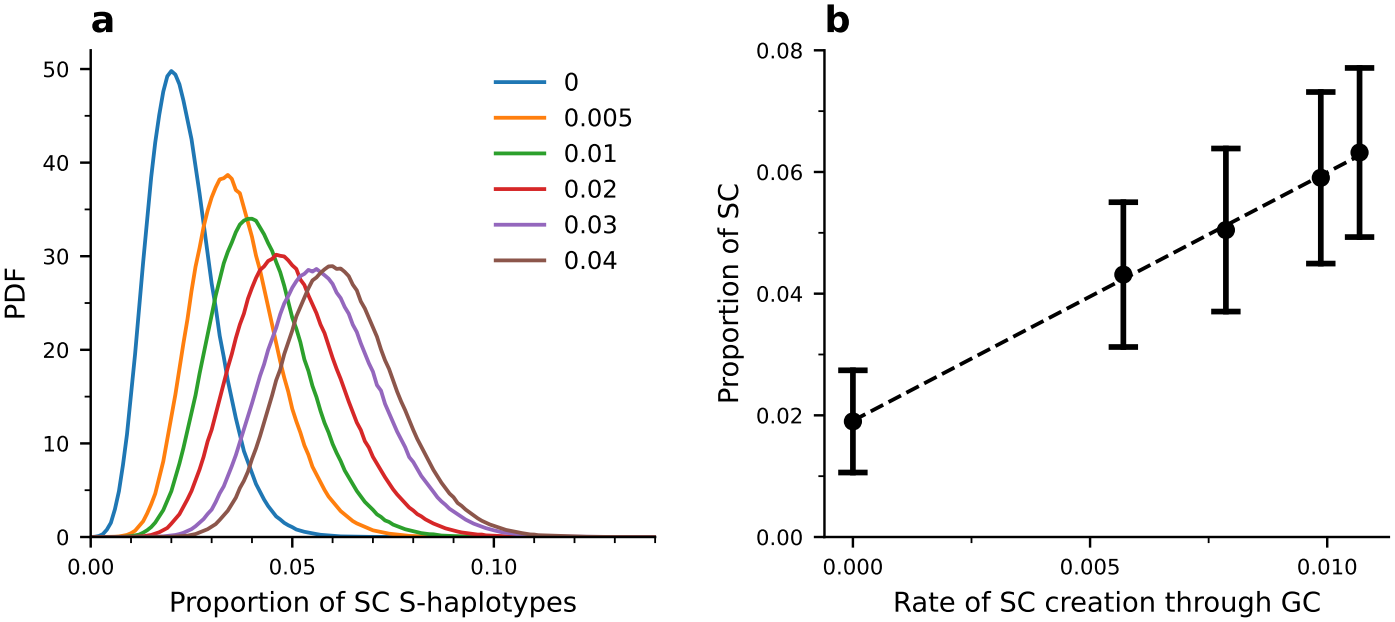
The proportion of self-compatible S-haplotypes in the population rises as the gene conversion rate increases. **(a)** We show distributions of the self-compatible population proportions under various gene conversion rates *µ_g_* (shown in different colors), collected in simulations. The blue curve represents a run without any gene conversion, provided here for reference. As shown, the population proportion of self-compatible S-haplotypes increases with *µ_g_*. Each distribution was computed from 5 independent simulation runs, in which the SC population proportion was recorded every generation following a 50,000-generation stabilization period, yielding a total of 1.25 million data points per distribution. **(b)** The mean SC population proportion plotted against the SC production rate through gene conversion. Error bars represent ± 1 standard deviation. We attempted a linear fit (dashed line), demonstrating that the increase in the SC population proportion is linear.

### Gene conversion has only a minor effect on the number of compatibility classes

A fundamental property of a self-incompatible population is its partition into mutually exclusive mating specificities, called in the context of our model ‘compatibility classes’, such that members of each class are incompatible with each other both as males and as females, but bidirectionally compatible with all members of all other classes. Indeed, we have previously demonstrated that our model exhibits spontaneous organization of almost the entire S-haplotype population into such compatibility classes, where the remaining unclassified S-haplotypes were usually only one mutation away from being affiliated with one of the compatibility classes [30]. The emergence of a new compatibility class in the collaborative non-self recognition model requires not only the emergence of a novel female specificity (RNase), but also that a great part of the population is equipped with the male specificity (SLF) capable of detoxifying the new RNase. Harkness *et al.* [31] previously proposed that gene conversion could accelerate the emergence of new classes by horizontally transferring the SLF compatible with the new RNase to additional genetic backgrounds, obviating the need for multiple SLF mutations introducing this SLF independently at each genetic background. In our model, in contrast, it is usually sufficient for the SLF mutation to appear only once, even in the absence of gene conversion, owing to the promiscuity of protein-protein molecular recognition. Here, we test whether gene conversion, in addition to mutations, further enhances the number of compatibility classes. We ran our evolutionary simulation at different GC rates and classified the resulting S-haplotype population (Methods). We quantified both the number of classes obtained and the population proportion that is classified. In Fig. 6a, we illustrate the distribution of the number of compatibility classes obtained at different gene conversion rates. For reference, we show the number of classes in the absence of gene conversion (blue curve). The change in the mean number of classes following the change in the GC rate is very minor, about 0.6 more classes on average, or less than 12.9%, between the no-conversion and maximum-conversion rate tested. This rise was also inconsistent across runs. In particular, the mean increase in the number of classes due to gene conversion is considerably smaller than the variance between runs (Fig. 6b). Although we are assessing the number of classes, reflecting the balance between class emergence and decay processes, rather than the class emergence process alone, we believe that class decay should not be affected by gene conversion. Previous work has shown that class decay results from the emergence of a novel RNase incompatible with an existing class [31, 30]. Thus, we do not expect gene conversion to affect the class decay process, as it does not produce any new genes, but only shuffles the existing ones.

**Figure 4:**
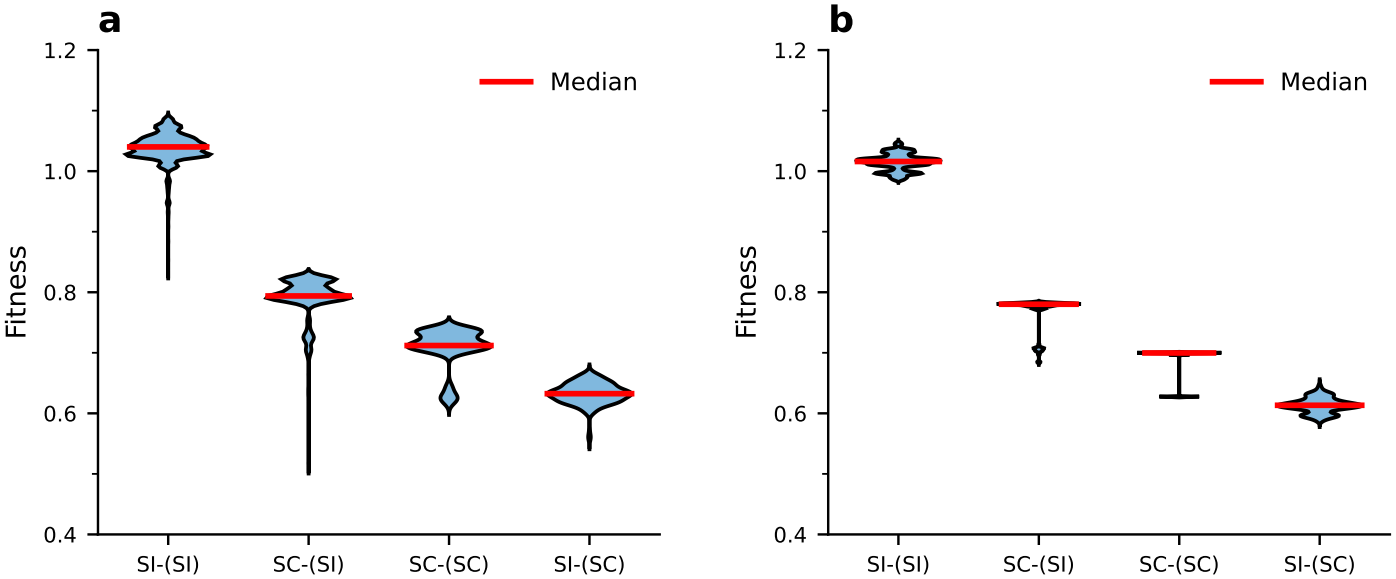
S-haplotype fitness depends on its self-(in)compatibility. Distributions of fitness - the mean number of next-generation S-haplotypes descending from a current-generation S-haplotype - accounting for its reproductive contributions both as male and as female. Since females function as diploids, an S-haplotype contribution as a female also depends on its homolog. Thus, we distinguish four kinds of S-haplotypes: SI-(SI), SC-(SI), SI-(SC) and SC-(SC), where the brackets () refer to the homolog. Each distribution is based on the fitness of multiple S-haplotypes obtained in simulation. **(a)** shows the fitness distributions in the absence of GC, and **(b)** shows them under the highest GC rate of 0.04 events per S-haplotype per generation. While the distribution widths change with GC, the mean and median fitness values are insensitive to GC. We find that full SI (an SI S-haplotype whose homolog is also SI) is significantly fitter than the other three, because it does not suffer from any inbreeding depression, as FSC and HSC do. Notably, SC-(SI) is fitter than SI-(SC): both equally suffer as females from inbreeding depression, because of their one SC S-haplotype, but the former has an advantage as a male that can self-fertilize, while the latter cannot.

A complicating factor is that the population proportion affiliated with compatibility classes might also be affected by gene conversion. This is partly due to the increase in SC population proportion (Fig. 3), which by definition could not belong to any of the classes. In Fig. 6c we show the distribution of the population proportion affiliated with any of the classes, as obtained under different gene conversion rates. In the absence of any gene conversion, 98% of the population is affiliated with classes, where the remaining unclassified 2% are SC (Fig. 3). Yet, even at the highest gene conversion rate, *µ_g_* = 0.04, SC individuals only partially account for the rise in the unclassified proportion: whereas approx. 8% of the population is unclassified, only 6% are SC (Fig. 3). The remaining unclassified S-haplotypes are likely SI but lack compatibility with at least one class.

### Evolution favors low gene conversion rates

Until now, we assumed the GC rate to be fixed and uniform throughout the population. However, the GC rate is an evolvable trait that could mutate and be under selection. So far, we have observed three possible outcomes of gene conversion, each with different effects on population fitness. Gene conversion increases the proportion of self-compatible individuals, thereby negatively affecting fitness (Fig. 4), but also promotes the population’s genetic diversity and contributes slightly to the emergence of new compatibility classes. A higher number of classes increases the population’s mean fitness, because it decreases the population proportion of maternal plants that a pollen grain cannot fertilize. Higher genetic diversity is thought to enhance the emergence of new classes, which in turn increases fitness. To assess the fitness contribution of gene conversion and, in particular, to determine whether it is overall deleterious or beneficial, we next allowed the gene conversion rate to evolve. For that purpose, we considered the GC rate to be a quantitative trait encoded by an additional modifier gene, which we appended to the S-haplotype. We assume that this modifier gene is not subject to GC. In this more general model, S-haplotypes in the population can differ in their GC rates. In particular, homologous S-haplotypes do not necessarily have the same GC rate. The gene conversion rate of an S-haplotype *µ_g_*(*i*) designates the rate at which it receives genes from its homologous S-haplotype (Fig. 7b). To simulate mutations in the gene conversion rate, every generation, S-haplotypes are randomly chosen with probability *f_g_* = 1*/*30 to mutate their gene conversion rate from their current value *µ_g_*(*i*) to *µ_g_*(*i*) + Δ*µ_g_*, where Δ*µ_g_* was drawn from a normal distribution 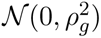 centered around zero, with standard deviation *ρ_g_* (Fig. 8a). To ensure that the gene conversion rate remains positive and bounded, we assumed reflecting boundaries of the mutational process (see Methods).

**Figure 5:**
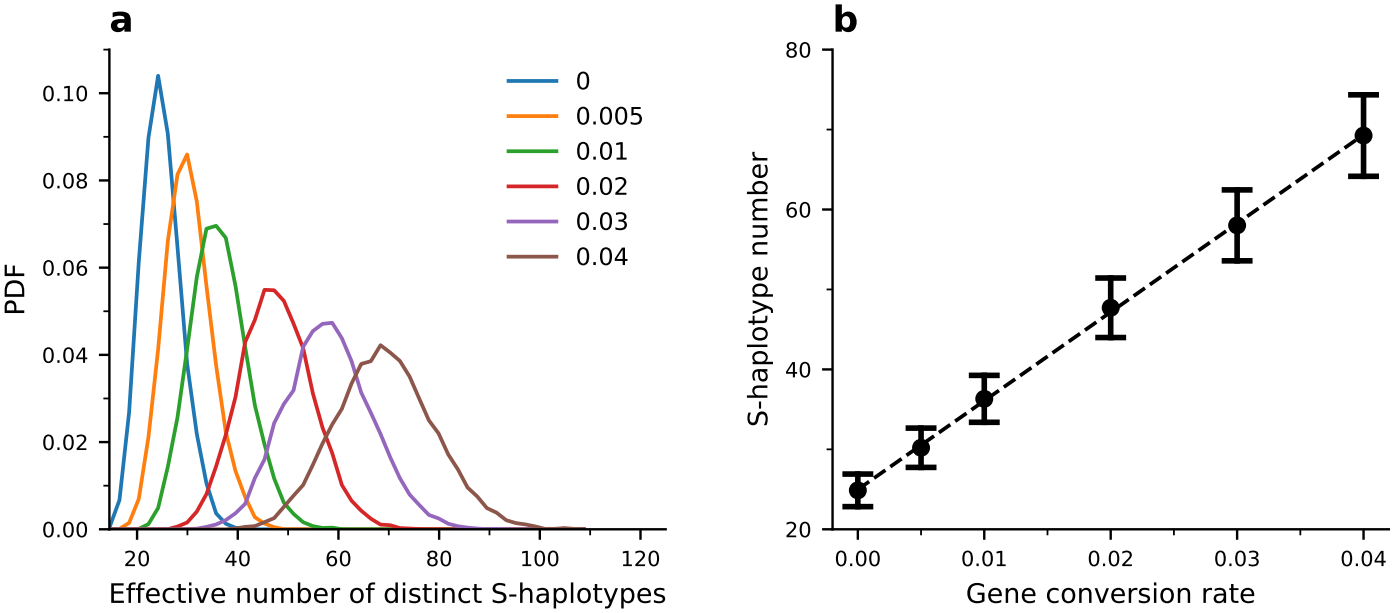
The Effective number of unique S-haplotypes in the population increases with the gene conversion rate. **(a)** Distributions of the effective number of distinct S-haplotypes in the population (see Methods). The blue curve shows a run without gene conversion, provided for reference, while the other curves represent increasing gene conversion rates (see legend). As shown, the effective number of distinct S-haplotypes increases with the gene conversion rate, while the total population size remains fixed at 1000 S-haplotypes (500 diploids). S-haplotypes are considered distinct if they differ in at least one position. Each distribution was calculated from 5 independent runs, with population state recorded every 100 generations following a stabilization period of 50,000 generations, yielding 15,000 data points per distribution. **(b)** The mean effective number of unique S-haplotypes plotted against the gene conversion rate. Error bars represent ± 1 standard deviation. A linear fit (dashed line) demonstrates that the number of unique S-haplotypes increases approximately linearly with the GC rate.

We initialized the population with *µ_g_* values uniformly sampled from [0, 0.1] and let it evolve for 50,000 generations, also allowing mutations in the GC rate for every S-haplotype. As S-haplotypes are selected to reproduce, selection should also indirectly acts on their gene conversion rate if the latter affects their reproductive capacity. In Fig. 8b, we show distributions of the population-mean gene conversion rates obtained at different time points and across multiple runs. Different curves represent different *ρ_g_* values. The mean values of these distributions range between 0.005 and 0.02. For reference, we show in Fig. 8c the population mean gene conversion rates obtained in neutral control runs, in which the gene conversion rates followed the same evolutionary process, but unlike the selection runs, partners were randomly assigned for reproduction, regardless of their compatibility with each other (Methods). In contrast to the populations under selection that yielded, on average, low gene conversion rates, the neutral control runs yielded uniform distributions, spanning the entire range of gene conversion rates allowed in the simulations [0,0.1]. In Fig. 8d, we show within-population distributions of GC rates, demonstrating that the most prevalent GC rate is zero. Additionally, we tested the invasion of a mutant with one gene conversion rate into a background population with a different one. In these simulations, the GC rates did not mutate but were subject to selection, and we tested the competition between the two sub-populations. The invading mutant population size was set as the size of the largest compatibility class, approximately 13% ± 3% of the entire population.

**Figure 6:**
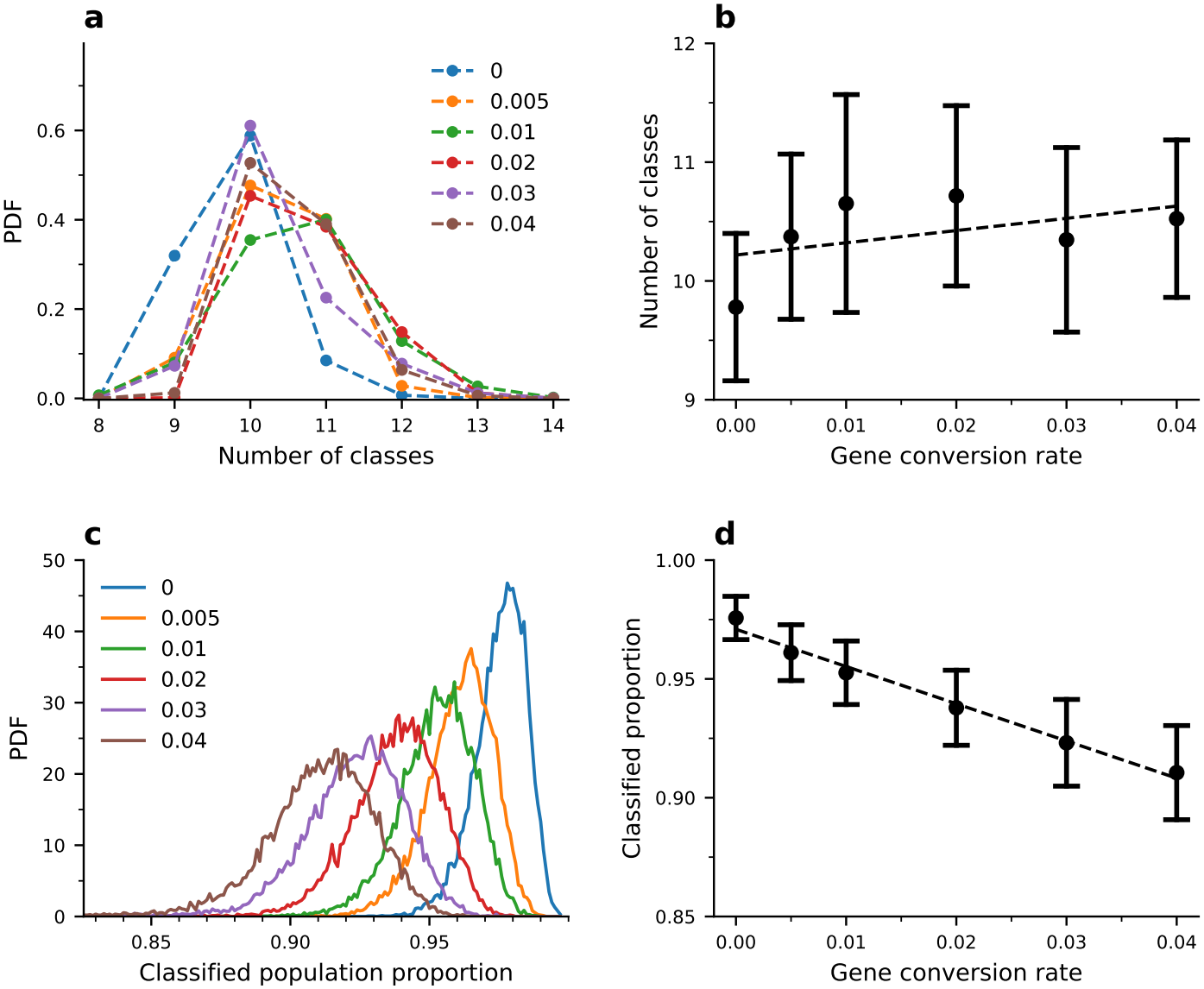
Gene conversion shows no significant effect on the number of compatibility classes, despite the increase in the population proportion not affiliated with any class. **(a)** Distributions of the number of compatibility classes in the population, collected in a simulation. The smallest class size considered was 10 S-haplotypes. The blue curve shows a run without gene conversion for reference, while the remaining curves show increasing gene conversion rates. **(b)** Mean number of classes plotted against the gene conversion rates. Error bars represent ±1 standard deviation. **(c)** Distributions of the classified S-haplotype population proportions. We observe that the proportion of classified S-haplotypes decreases with the gene conversion rate. Each distribution was calculated from 6 independent runs, with data recorded every 100 generations after a stabilization period of 50,000 generations, yielding 15,000 data points per curve. **(d)** The mean classified population proportion plotted against the gene conversion rate. Error bars represent ±1 standard deviation. A linear fit (dashed line) indicates that the proportion of classified S-haplotypes decreases approximately linearly with the gene conversion rate.

When we tested the invasion of a mutant with a high gene conversion rate of 0.1 [events per S-haplotype per generation] into a background population with zero gene conversion, we found that the mutant population became extinct, with 57 generations as the median time for extinction (see Fig. S1a for the distribution of extinction times). Conversely, we tested the invasion of a mutant with zero GC rate into a background population with a high GC rate of 0.1. In this case, we found that in most runs there was long-term co-existence of the two sub-populations; in one case, the zero GC mutant took over, but in none of the runs did it become extinct (Fig. S1b and Supplementary text). Taken together, these results indicate that selection pressure reduces gene conversion to a tolerable level, though not always eliminating it, suggesting that high gene conversion rates are deleterious.

### The harmful effects of gene conversion are alleviated by the S-haplotype genetic architecture

A gene conversion event does not necessarily alter the recipient S-haplotype compatibility phenotype. Given the potentially harmful effects of gene conversion, as we showed in the previous section, one may wonder whether these effects are partially mitigated by other means, such as the S-haplotype synteny. For example, a compatibility change following gene conversion is avoided if SLF genes with equal or similar compatibilities are located in the same S-haplotype position. In this section, we explore whether selection against the harmful effects of GC promotes associations between gene position and function beyond those expected by chance. Even without GC, such correlations routinely arise from shared ancestry among S-haplotypes. With GC, however, such patterns could be disrupted if gene conversion reshuffles the genes’ functional roles. To quantify the associations induced by GC, we distinguished two types of GC events: neutral ones, which do not affect the compatibility of the recipient S-haplotype, and events transforming a self-incompatible recipient S-haplotype into a self-compatible one. Note that the reproductive success of an S-haplotype is determined by the collaborative detoxification abilities of its entire SLF repertoire. Since distinct SLFs can overlap in the RNase sets they detoxify, it is possible that an SLF gene is replaced by one with a different compatibility, yet the overall S-haplotype compatibility does not change. We consider such cases as neutral. In Fig. 9 we show the proportions of neutral and SC-causing GC events against the gene conversion rate at play. Remarkably, approximately 42% of the events are neutral under a low GC rate of 0.01, and this proportion increases to nearly 68% of the events under the highest rate tested of 0.04 (blue curve). Complementary to that, the proportion of SC-causing events decreases from nearly 60% to less than 30% in the same range of GC rates. The proportions shown in both curves do not sum to 1 because a GC event could alter an S-haplotype’s compatibility with others but leave it self-incompatible. The increased prevalence of neutral events at high GC rates can be viewed as a form of resilience selected for by GC: the probability that a GC event will not affect the S-haplotype in the following generation increases its survivability.

**Figure 7:**
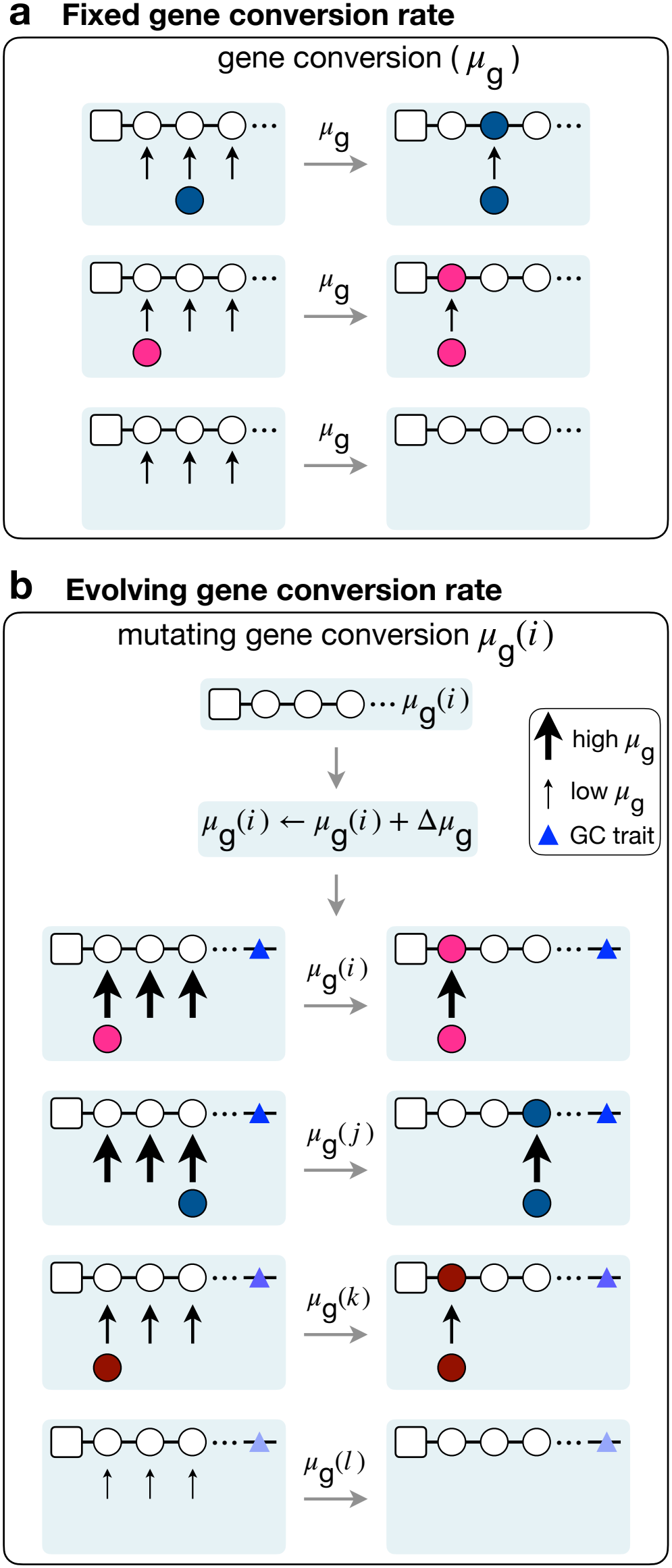
Schematic description of the evolution of gene conversion rate in our model. **(a)** The basic model where the GC rate is fixed and uniform throughout the population. **(b)** The GC rate can evolve and vary among S-haplotypes. The triangle added to each S-haplotype *i* represents a modifier allele encoding its GC rate *µ_g_*(*i*), namely its propensity to accept genes from its homolog.

**Figure 8:**
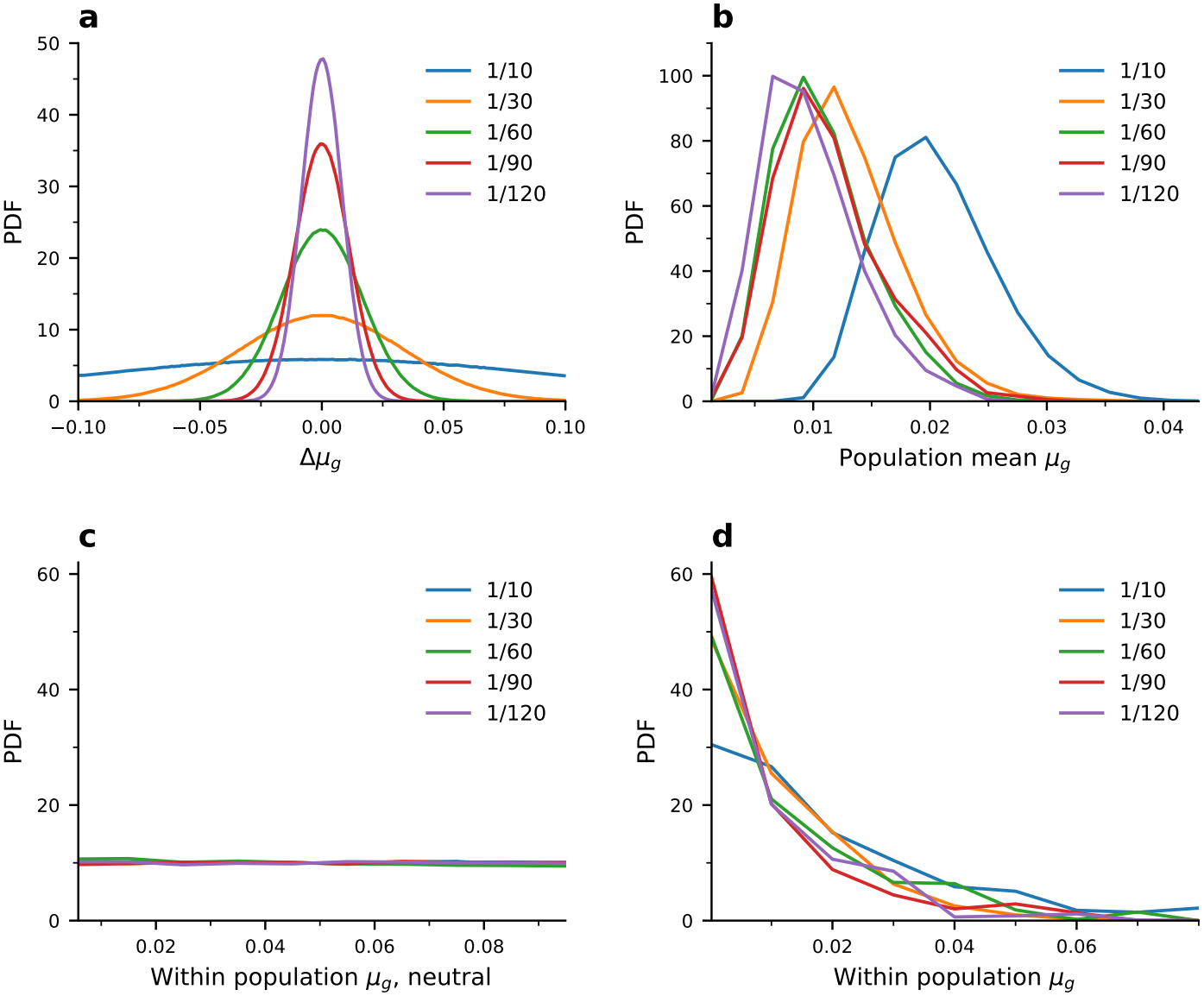
Evolution favors low gene conversion rates. **(a)** The distributions from which the mutations Δ*µ_g_* in the gene conversion rate were drawn. Different curve colors denote different standard deviations *ρ_g_* of the distribution from which GC mutations were picked. **(b)** Distributions of the population mean GC rates, while the GC rate was allowed to evolve. **(c)** Probability density functions of the population mean GC rates in neutral control runs. To avoid selection, partners for reproduction were assigned at random, regardless of their compatibility, while mutation and GC occurred as in the regular runs (Methods). Unlike the distributions obtained under selection (b), the neutral control runs all yield the same uniform distribution of gene conversion rates spanning the entire range tested. **(d)** Within-population distributions of the gene conversion rates, obtained in simulations, all show that the most common gene conversion rate in the population is zero. The data are based on 10 runs, with rates recorded every generation after a stabilization period of 50,000 generations, yielding 1.5 million data points in total.

**Figure 9:**
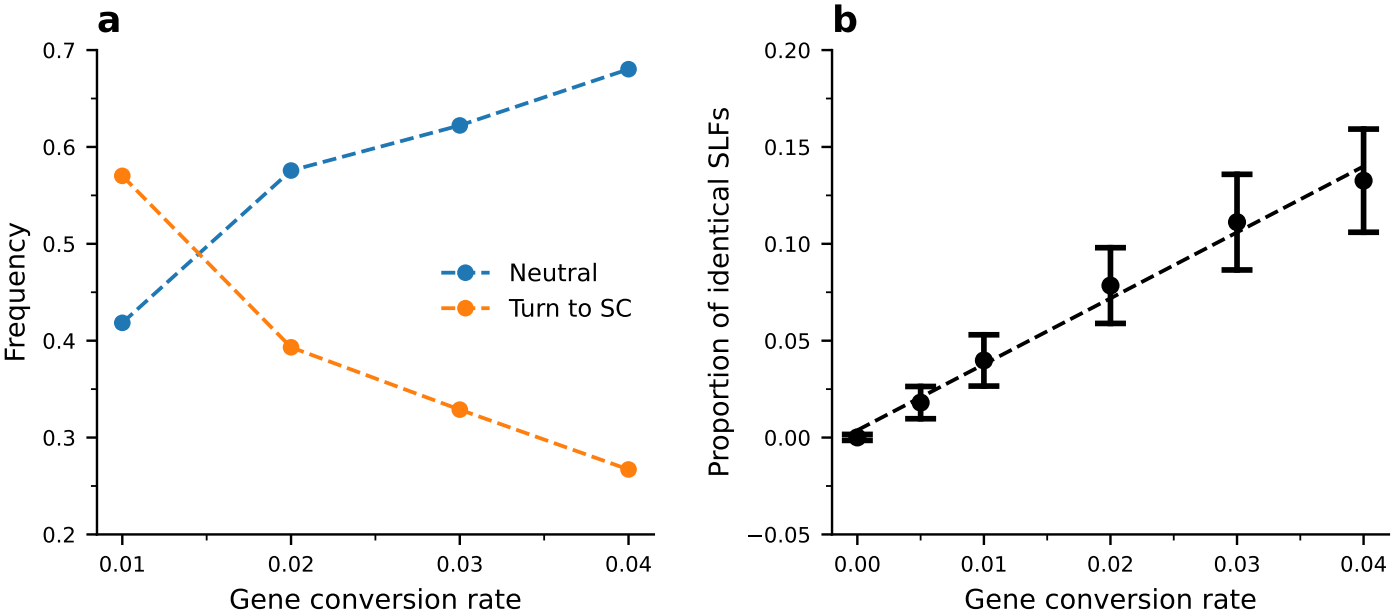
Gene conversion affects the S-haplotype genetic architecture in a way that reduces its harmful effects. **(a)** We show the proportions of neutral gene conversion events, namely events that leave unaffected the recipient S-haplotype’s compatibility with the entire population (blue); and the proportions of gene conversion events modifying an S-haplotype from SI to SC under different gene conversion rates (orange), showing that the proportion of neutral GC events increases, and the proportion of events causing SC decreases with the gene conversion rate. These proportions are averages over multiple time points from 5 independent runs of 300,000 generations each, after discarding the first 50,000 generations. The neutral proportions were calculated across all gene conversion events, and the SC-causing proportions were calculated from the subset of events that hit SI S-haplotypes. All events were considered at the generation they occurred, regardless of whether they later survived. **(b)** The proportion of homologous SLF genes that are identical increases with the gene conversion rate. Circles show mean values, and the error bars represent one standard deviation. The dashed line is a linear fit.

What could underlie the surprisingly high proportion of gene conversion events that are neutral? We further checked whether the genetic architecture of the S-haplotype could at least partially explain that.

We calculated the proportion of homologous SLF pairs that are strictly identical to each other. Such identical genes could be the mere outcome of previous gene conversion events that survived selection. Additionally, they enable further gene conversion at these positions in the future, as these events would be neutral, too. Indeed, we find that the proportion of identical homologous genes increases approximately linearly with the GC rate from nearly zero under no GC to 0.13 of the SLF pairs under the highest rate tested (Fig. 9b). The linear relationship between the identical SLF proportion and the GC rate suggests that this is a direct effect of gene conversion events, rather than selection favoring some S-haplotypes over others. Note, however, that the proportion of identical SLF pairs is much lower than the proportion of GC events that are neutral. For example, under the highest rate of 0.04, only 13% of the SLF pairs are identical, whereas 68% of the events are neutral. While some neutral events could be due to the conversion of identical genes that had likely undergone GC in the past, this explains only ≈ 20% of the neutral events. Most of the neutral events are likely due to transfer of SLFs that are non-identical to their homolog, yet do not alter the recipient S-haplotype compatibility with respect to the population.

## Discussion

Self-incompatibility (SI) systems in plants prevent self-fertilization and enhance within-population genetic diversity. The proper functioning of self-incompatibility mechanisms requires tight linkage between the S-haplotype genes; indeed, crossover recombination is nearly suppressed in the S-haplotype - the genomic locus encoding the SI genes. The requirement for tight linkage is especially stringent in the non-self recognition (NSR) SI mechanism, which typically has long S-haplotypes containing 9-37 genes [11], compared with the much shorter S-haplotypes of the self-recognition SI mechanisms, which contain only 2-3 genes. Despite the suppression of crossover recombination, several instances of non-crossover recombination (gene conversion) were detected in the S-haplotype of species employing this mechanism. Gene conversion was previously proposed to have several potential impacts on the evolution of the SI system. Specifically, the emergence of self-compatible individuals and some reductions in between-haplotype genetic diversity were attributed to gene conversion [15]. Gene conversion was also theoretically proposed to trigger the evolutionary emergence of new mating specificities [31]. Although these different impacts of gene conversion could compensate for each other, they have not been consistently evaluated within a framework that accounts for all of them.

Here, we examined gene conversion in the SI system using a unique population-genetic model that simultaneously incorporates mutation, random mating, and stochastic dynamics and consistently accounts for the various impacts of gene conversion altogether.

We found that gene conversion increases the proportion of self-compatible (SC) S-haplotypes, but at the rates tested, SC S-haplotypes remain a minority and the SI mechanism persists (Fig. 3). Gene conversion also elevates the population’s genetic diversity (Fig. 5). Despite the increase in diversity, the number of compatibility classes only modestly increased with gene conversion (Fig. 6), proposing that gene conversion is unlikely to be the main driver of the evolutionary emergence of novel mating specificities, as previously proposed [31].

Finally, when we let the gene conversion rate mutate and vary across S-haplotypes, we obtained broad distributions of the GC rate, peaking at zero, with a mean of around 0.01 events per S-haplotype per generation. This is in marked contrast to neutral control runs, in which the gene conversion rate was uniformly distributed (Fig. 8). This result suggests a selection pressure acting to reduce gene conversion. To further elucidate the fitness effects of gene conversion, we compared the per-S-haplotype reproductive capacity of SC and SI S-haplotypes. We found that SI S-haplotypes whose homolog is also SI superseded all other genotypes in their reproductive capacity (Fig. 4). Because the main effect of gene conversion is an increase in the population proportion of SC S-haplotypes, this explains why GC is selected against. Interestingly, we also found that following an increase in GC rate, the S-haplotype genetic architecture adapts to partially mitigate the harmful effects of gene conversion, such that a gene conversion event replacing one gene with its homolog will have no effect. Since gene conversion is reduced but not eliminated when we let its rate evolve, one may ask whether this is because the genetic architecture adaptation brings it to a tolerable level, making it only mildly deleterious, or whether gene conversion carries hidden benefits. In Fig. 8b we show that the population mean GC rate increases with the mutational step size Δ*µ_g_* (Fig. 8b), as expected if the mean is set by a balance between selection pushing *µ_g_* toward zero and mutation pushing it away from the reflecting boundary; this argues against a hidden benefit of GC at the rates tested.

Most previous models of the self-incompatibility system accounted for mutation alone as the evolutionary process driving the S-haplotype evolution [27, 29, 28] and did not consider the contribution of gene conversion. The only exception is the work of Harkness *et al.* [31], which treated gene conversion analytically, accounting separately for its contribution to the SC population proportion and to the horizontal propagation of novel SLF alleles across S-haplotypes, proposing that it could facilitate to the emergence of novel mating specificities. A crucial difference between the model of Harkness *et al.* (and others) and ours is that previous models assumed one-to-one interactions between RNase and SLF proteins. Thus, the emergence of a novel mating specificity required the appearance of a novel RNase on one genetic background and a novel SLF compatible with that RNase on multiple genetic backgrounds within a short time period. This was proposed to happen either via multiple mutation events occurring independently on each genetic background [29] or via a single mutation that later propagates horizontally via gene conversion to the other genetic backgrounds [31]. In contrast, our model assumes promiscuity in molecular recognition and allows many-to-many interactions between RNases and SLFs, consistent with empirical findings [13, 36]. Thanks to the promiscuity of molecular recognition, a novel RNase is often compatible with the already existing SLFs, obviating the need for the independent emergence of a new SLF on each genetic background, as previously thought [30]. Consequently, when promiscuity is assumed, the added value of gene conversion to the formation of new classes is only minor (Fig. 6). That is, despite the increase in diversity associated with gene conversion, where genetic diversity was previously found to promote the emergence of novel mating specificities [30].

Gene conversion events typically involve very short DNA fragments, with lengths of 25-50 reported, for example, in *Arabidopsis* [40]. The shortness of these fragments makes their detection challenging. Estimates of gene conversion rates in several plants (e.g., *Arabidopsis* and rice), yield a broad range of values from 0.03 to 9.22 cM/Mb [41, 42, 43, 40]. As recombination is suppressed in the S-haplotype, gene conversion is the dominant mechanism of gene exchange, whereas at most genomic loci both crossover and non-crossover recombination co-occur. In that sense, the S-haplotype is reminiscent of animals’ sex chromosomes. As we found no gene conversion estimates specifically for plants’ S-haplotype, we refer to an estimate of the gene conversion rate for the X chromosome of Drosophila, quantified as 10*^−^*^6^ per amino acid [44]. Assuming that the gene conversion rate in the S-haplotype of plants is similar and rescaling to its size, this value translates to ∼ 10*^−^*^4^ − 10*^−^*^3^ per S-haplotype per generation in our case of 9 SLF genes plus one S-RNase, each encompassing 18 amino acids.

Our model includes several simplifications. It only enables the conversion of single complete SLF genes, not gene fragments or longer genomic stretches that include more than a single gene. Since genes are sparsely distributed in the S-haplotype [16], our assumption that only a single gene is converted at a time is reasonable. Moreover, our model does not include the entire gene sequence but only considers the protein-protein interaction domains. These interaction domains are estimated to include only 10-20 AAs [45, 46], and we use *L* = 18 AAs as our default. Thus, even if only a gene fragment is converted, it is reasonable to assume that the entire interaction domain is converted altogether. We did not consider the conversion of the RNase genes. Indeed, empirical evidence for gene conversion showed conversion only of SLF genes, not of RNases [15]. Besides the larger number of SLF genes, compared to only a single RNase, the conversion of RNases is expected to always cause self-compatibility and consequently be deleterious, while the conversion of SLFs could often be neutral and hence tolerated. Thus, even if an RNase is converted, it is expected to be short-lived.

In a previous work from our lab [33], three distinct mating regimes of the SI system were described depending on the magnitudes of the inbreeding depression and interaction promiscuity parameters: full self-incompatibility, full self-compatibility, and a mixture of both with unstable proportions. In the present study, we focused only on the first regime of full self-incompatibility, by assuming a high inbreeding depression and an abundance of non-self pollen. Thus, self-compatibility is strongly disfavored. Self-compatibility could be advantageous, though, if inbreeding depression is low as well as in sparse populations where non-self pollen could be scarce [47], for example, when colonizing new territories. Testing our model with lower inbreeding depression values and accounting for pollen limitation should reduce the fitness penalty of self-compatibility, allow a larger proportion of self-compatible individuals in the population, and potentially alter some of our conclusions regarding the balance among the different roles of gene conversion.

We predict that GC occurrence induces identity among homologous SLF paralogs. It would be interesting to validate this prediction using S-haplotype genomic data. Moreover, we predict that a significant proportion of conversion events will be neutral, even if the SLFs are not identical. This prediction can be tested empirically by comparing the sets of RNases detoxified by homologous SLF genes, and by assessing whether the RNase repertoire detoxified by the entire S-haplotype is modified following the conversion of a single SLF.

Self-recognition (SR) SI and non-self recognition (NSR) SI mechanisms markedly differ in the lengths of their S-haplotypes. We expect GC events to be more common on longer S-haplotypes, as observed in the NSR, than on shorter S-haplotypes as in the SR. Yet we have demonstrated that GC in the NSR does not necessarily cause SC and is often neutral. In contrast, GC in the SR-SI is expected to always cause self-compatibility and, consequently, be more strongly selected against. It would thus be interesting to compare the frequency of GC events across these mechanisms and estimate the selection intensity acting on each.

From a genome evolution perspective, the S-haplotype genomic region maintains suppressed recombination, which could have several implications [48]. Genomic regions with low recombination exhibit strong linkage disequilibrium, yielding clusters of tightly linked genes, as is also known in the S-haplotype. However, such regions are also at risk of gradual degeneration due to mutation accumulation and the reduced efficacy of selection in purging them. At the other extreme, suppressed recombination is also associated with divergence and speciation (reviewed in [49, 50]). As for the S-haplotype, it exhibits high polymorphism, with no speciation, and shows no deterioration, suggesting strong balancing selection that preserves its gene combinations. Gene conversion is an additional process operating on the S-haplotype that works against recombination suppression and partially erodes genetic divergence. To disentangle the effects of the different ongoing genomic processes, it is important to elucidate the role of gene conversion in the evolution of the S-haplotype. More broadly, it is interesting to understand under which conditions suppressed recombination leads to different potential outcomes, and what the relative roles of the underlying processes are in determining this fate.

## Author contributions

T.F. conceived the presented idea, supervised the work, and wrote the manuscript. D.S. wrote the simulations and analyzed the data. A. J. analyzed data and produced the figures. All authors have read and agreed to the published version of the manuscript.

## Data availability

The authors declare that all data supporting the findings of this study are available within the article and its Supplementary Information file.

## Code availability

The code is publicly available on gitHub repository: https://github.com/Tamar-Friedlander-Lab/gene-conversion-cnsr.git

## Acknowledgments

The authors thank Koren Erad for comments on the manuscript.

## Methods

### The model

The model parameters and their default values (unless specified otherwise) are summarized in Table 1.

### Initialization of the S-haplotype population

We initialize the S-haplotype population with *n* = 10 distinct types of S-haplotypes, in equal frequencies. Each of these S-haplotype types is self-incompatible and bidirectionally compatible with the remaining *n* − 1 types. We employ the following steps to draw these initial types:

1. **Draw S-RNases sequences**: First, generate *n* distinct S-RNases R = {R_1_ *. . .* R*_n_*} by randomly drawing sequences from the prior AA distribution *P_a_*.
2. **Draw SLFs sequences**: Construct 10 pools where each pool P*_i_*, *i* ∈ (1 *. . . n*), contains *m* SLF sequences, that can detoxify the *i*-th S-RNase, and potentially others as well. To construct the SLF pools, we generate SLFs one at a time, check which S-RNase(s) each detoxifies, and add that SLF to the corresponding pool(s). Any SLF that does not detoxify any S-RNase or that detoxifies all of them is discarded. Repeat this step until each pool has *m* SLF sequences.
3. **Form** *N* **self-incompatible and complete S-haplotypes**: For each S-RNase R*_i_* ∈ R, choose in total *n* − 1 SLF genes, one from each pool P*_j_*, *j* ∈ (1 *. . . n*), *j* ≠ *i* and make sure none of these SLFs detoxifies R*_i_*. If it does, replace it with another SLF from the same pool until an SLF that does not detoxify R*_i_* is found.
4. After generating *n* distinct S-haplotypes, we construct an initial population of size *N* using 2*N/n* copies of each S-haplotype, and shuffle their order.
5. **Construct** *N* **diploid genotypes** by randomly pairing distinct S-haplotypes. No homozygous genotypes are formed.

The above procedure produces SLFs that can potentially match multiple S-RNases each. Alternatively, to construct an initial population with only one-to-one S-RNase-SLF interactions, each pool P*_i_* should contain SLFs that detoxify the *i*^th^ S-RNase alone.

### The simulation conceptual life-cycle: mutation, gene conversion and reproduction (Fig. 2)

1. **Mutation**: Each amino acid in each sequence can mutate with probability *µ* per generation. If an amino acid is chosen to mutate, it is replaced by a randomly chosen amino acid drawn from the prior distribution of amino acids, *P_a_*.
2. **Gene conversion**: Gene conversion events occur with probability *µ_g_* per S-haplotype per generation. Every generation, pick the S-haplotypes that will receive a gene from their homologous S-haplotype. For each S-haplotype chosen, pick one SLF gene uniformly at random. That gene will be replaced by the homologous SLF gene.
3. **Selection of a maternal parent**: Pick a diploid maternal plant for reproduction, chosen uniformly from the entire population.
4. **Selection of a paternal parent**: We distinguish between three types of maternal plants: (i) fully Self-incompatible (SI): neither maternal S-haplotype can detoxify both maternal S-RNases of the diploid; such individuals reject all their self-pollen. (ii) Half self-compatible (HSC): one maternal S-haplotype can detoxify both S-RNases of the diploid and can self-fertilize, while the other is self-incompatible and cannot. (iii) Fully self-compatible (FSC): both maternal S-haplotypes can detoxify both S-RNases of the diploid, and all self-pollen is accepted. Maternal FSC and HSC candidates can be fertilized by self-pollen with probability *α* or 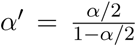 , respectively. Alternatively, if self-pollination did not occur, the maternal plant can also be fertilized by non-self pollen. In contrast, SI maternal plants can only be fertilized by non-self pollen. For SI maternal parents, and for FSC and HSC for which self-fertilization did not occur, randomly pick a paternal S-haplotype from the entire population and test its compatibility with the maternal parent. If it can detoxify both maternal S-RNases, keep it. Otherwise, if it is not compatible with the maternal parent, pick another paternal parent and test its compatibility with the maternal parent again, up to a maximum of *k* attempts to find a paternal parent.
5. **Offspring formation**: Once a compatible paternal parent (either self or non-self) was found, form an offspring between the diploid maternal plant and the haploid pollen, following Mendelian rules. While all offspring produced by non-self fertilization are kept, an offspring produced via self-fertilization is eliminated with probability *δ*, a parameter representing the inbreeding depression intensity.

Steps 3-5 can either result in a single offspring or none (due to failure of all *k* fertilization attempts or elimination of an offspring produced via self-fertilization). We repeat steps 3-5 until *N* offspring are formed. The offspring population then replaces the parental population.

Steps 1-5 form a single generation. Repeat these steps until the desired number of generations is reached.

### Computationally efficient implementation of the offspring formation

The reproduction algorithm described above produces offspring that are immediately eliminated due to inbreeding depression. Thus, to reach a population of *N* offspring, parental choice must repeat more than *N* times. To save runtime, steps 3-5 were replaced with a more efficient but mathematically equivalent algorithm, described below.

This algorithm skips doomed matings by pre-weighting the draw of maternal plants based on their expected offspring survival, as follows: Let *α_i_* be the effective self-fertilization probability of maternal plant *i*:

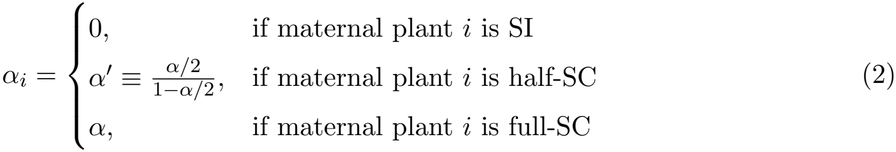

Let *δ* be the death probability of a zygote formed via self-fertilization, and assume that all offspring formed via outcrossing survive. The expected survival of offspring produced by maternal plant *i* then reads:

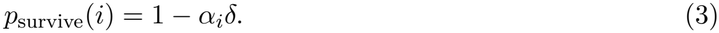

We therefore pick maternal parents with weights *w_i_*,

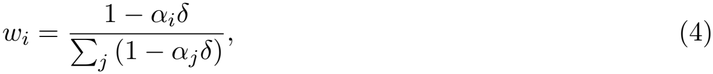

where the summation in the denominator is over the offspring survival probabilities of the entire population. This approach is mathematically equivalent to simulating all matings and eliminating those that perish, which we originally did and compared to this method. Having picked the maternal parents, we calculate for each the proportion *β_i_* of offspring that will be produced by self-fertilization and survive:

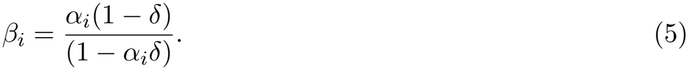

For FSI maternal parents, *β_i_* = 0, because no self-fertilization can occur, while for HSC or FSC, *β_i_ < α_i_* owing to the loss of offspring due to inbreeding depression. The remaining 1 − *β_i_* proportion of offspring will be produced by outcrossing.

### Evolution of the gene conversion rate

Lastly, we implemented a module that allows for non-uniform and mutating gene conversion rates in the population. We added a hypothetical modifier allele in each S-haplotype, encoding the rate with which the S-haplotype could receive a gene from its homologue. The gene conversion rate can then vary between S-haplotypes in the population and is heritable. Its value can increase or decrease via additive mutations of size Δ*µ_g_*, drawn from a normal distribution 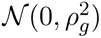. The gene conversion values could only vary within the finite range [0, 0.1]. To ensure that a mutation does not produce a gene conversion rate beyond that range, we used reflecting boundary conditions, such that the mutated gene conversion value *µ_g_*(*i*)*^′^* equals:

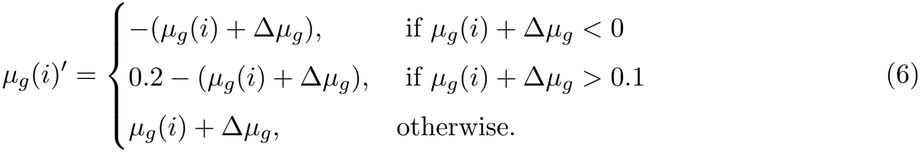

The gene conversion rate of each S-haplotype *µ_g_*(*i*) mutates with probability *f_g_* per generation.

An S-haplotype that has not mutated retains its current gene-conversion value, namely *µ^′^*_g_ = *µ_g_*. This time, we initialized the population with gene conversion rates uniformly sampled from [0, 0.1]. Note that, in general, the gene conversion rates of homologous S-haplotypes can differ from each other. Thus, an S-haplotype could contribute and receive an SLF gene with different probabilities.

#### Neutral control runs

To distinguish between adaptive and non-adaptive changes in the population gene conversion rates, we ran additional control runs. In these runs, the gene conversion rates of S-haplotypes were mutated as described above, but partner assignment for reproduction was random, regardless of matches and mismatches between the maternal and paternal parents. Hence, no selection was applied to the population.

**Table 1:** Model parameters and default values used in the simulation.

| **Parameter** | **Description** | **Range of values** | **Units** |
|---|---|---|---|
| *δ* | Inbreeding depression intensity | 0.9 |  |
| *α* | The proportion of self-pollen out of the to-tal compatible pollen received by an FSC maternal plant | 0.83 |  |
| *E*<sub>th</sub> | Energy threshold below which proteins are considered matching | −6 |  |
| *P*<sub>*a*</sub> | Prior amino acid frequencies [H, P, +, -] | [0.5, 0.265, 0.113, 0.122] |  |
| *N* | Population size | 500 |  |
| *T*<sub>max</sub> | Number of generations simulated | 300,000 |  |
| *μ* | Mutation rate | 10<sup>−4</sup> | per amino acid per generation |
| *μ*<sub>*g*</sub> | Gene conversion rate | [0, 0.1] | per S-haplotype per generation |
| *n*<sub>SLF</sub> | Number of SLF genes in an S-haplotype | 9 |  |
| *L* | Number of amino acids in a protein | 18 |  |
| *k* | Number of non-self mating attempts per maternal plant chosen for outcrossing | 5 |  |
| *ρ*<sub>*g*</sub> | The standard deviation of the distribution from which the mutation size Δ*μ*<sub>*g*</sub> is drawn | [1/120, 1/10] |  |
| *f*<sub>*g*</sub> | The probability of mutation in *μ*<sub>*g*</sub> | 1/30 | per S-haplotype per generation |

#### Four biochemical categories of amino acids (AA)

We classify the 20 AAs into four biochemical categories: hydrophobic (H), neutrally polarized (P), positively charged (+), and negatively charged (–). The prior frequencies of the biochemical categories are given by *P_a_*{H, P, +, −} = {0.5, 0.265, 0.113, 0.122} respectively [30]. Table 2 details the interaction energies between all possible pairs of amino acids [51]. The new value of an amino acid chosen to mutate in the simulation is randomly drawn from the prior distribution *P_a_*.

**Table 2:**
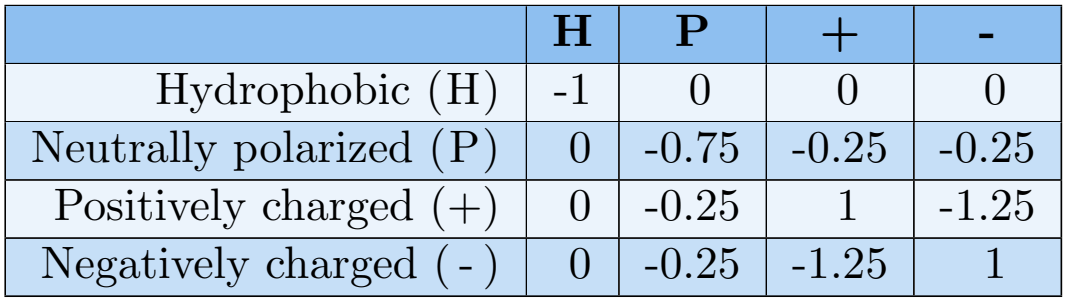
Interaction energies between all pairs of amino acids.

### Simulation data analysis

#### Classification algorithm

Every 10 generations, we classified the set of S-haplotypes in the population according to their compatibility phenotype. The classification should obey the following two requirements. First, an S-haplotype affiliated with a class should not be compatible, either as male or as female, with any other member of the same class. Second, it should be compatible with all members of all other classes, both as male and as female. Under this definition, it is not guaranteed that all S-haplotypes are classified into any class. Specifically, self-compatible S-haplotypes cannot be associated with any class, because otherwise they could have fertilized their own class members. The division of S-haplotypes into classes is not unique. To ensure that the most frequent S-haplotypes are classified, we first ordered all self-incompatible S-haplotypes in the population by copy number in descending order. We then defined the most frequent S-haplotype to be the first class. Then, for each unclassified S-haplotype in turn, we tested its compatibility with the existing classes. If it was bidirectionally incompatible with all members of exactly one class and bidirectionally compatible with all members of all the remaining classes, we associated it with the class it was incompatible with. If it was bidirectionally compatible with all members of all existing classes, we defined a new class and associated this S-haplotype with that class. Otherwise, this S-haplotype remained unclassified, and we moved on to the next one. Importantly, our class definition refers only to the compatibility phenotype of S-haplotypes, rather than to their genotype. As our model allows for multiple partners per RNase/SLF, classes could be genetically heterogeneous.

#### Effective number

To quantify the population’s genetic diversity, we used the effective number of S-haplotypes in the population [39] defined as:

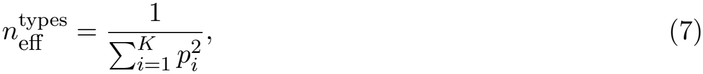

where *p_i_* is the frequency of type *i* in the population and *K* is the total number of types observed. We consider every distinct S-haplotype as a unique ‘type’. The value of the effective number is always between 1 and the number of distinct types in the population *K*. The maximum value *K* is attained in the special case that all *K* types are equally frequent, namely *p_i_* = 1*/K*, yielding 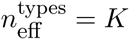. Any other frequencies deviating from equality yield a lower effective number, 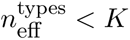. In the extreme case that one of the types dominates *p_j_* ≈ 1 and the other types are negligible *p_i_* ≈ 0, *i* ≠ *j*, the number of types is approximately 1, 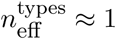.

#### Fitness estimation per S-haplotype in the population

We use the definition of fitness as the mean number of descendant S-haplotypes an S-haplotype will produce in the following generation. The calculation accounts for descendants produced by the S-haplotype as either a maternal or a paternal parent. We divide the S-haplotypes into four categories, accounting also for the diploid they are part of: SI-(SI) if both S-haplotypes of the diploid harboring the S-haplotype are SI, SC-(SC) if both are SC, and SC-(SI) if the S-haplotype considered is capable of self-fertilization but its homologous S-haplotype is not, and complementarily SI-(SC) if the homologous S-haplotype is capable of self-fertilization where the considered S-haplotype is not.

In Table 3, we detail the contributions of all S-haplotype categories both as maternal and as paternal parents.

**Table 3:**
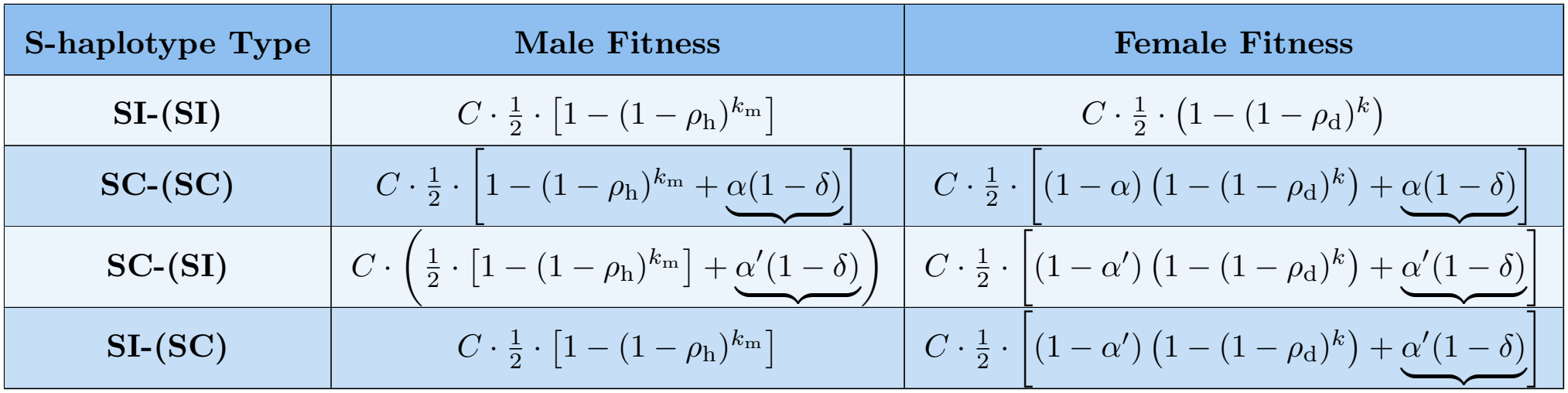
Paternal and maternal fitness contributions of S-haplotypes with various self-(in)compatibility statuses.

In the fitness calculation, we take a mean-field approach assuming that all females and males have similar properties, and thus take the mean property values as representative of the entire population.

*ρ*_d_ is the proportion of haploid males in the population that can detoxify both S-RNases of a diploid maternal plant. *ρ*_h_ is the proportion of diploid maternal plants in the population that an S-haplotype can detoxify, as a pollen (male). *k* is the maximal number of fertilization attempts a diploid maternal plant is given to find a compatible pollen, and *k*_m_ is the mean number of attempts as obtained in our simulation. The total fitness of an S-haplotype is the sum of its male and female fitness contributions to offspring production. Each fitness contribution includes outcrossing and self-fertilization terms, with the latter marked by a curly underbrace where applicable. The self-fertilization component is given by the *α_i_* of the diploid maternal plant multiplied by the offspring probability of survival (1 − *δ*), and a factor of either 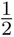 or 1, depending on whether all the relevant self-pollen originates from the same S-haplotype or not, respectively. The outcrossing terms of males and females are the probabilities that they find a compatible non-self partner. While the female has a fixed maximum number of attempts (*k*), the male’s number of attempts (*k*_m_) is determined by population dynamics and influenced by the mean compatibility between SLFs and S-RNases. Thus, we estimate this value based on the number of fertilization attempts per generation in our simulation data.

The factor 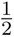 multiplying all the female contributions is there because we refer to the contribution of a single S-haplotype, whereas the maternal plant is diploid and has two types of ovules. Hence, on average, only half of the maternal plant’s offspring originate from each maternal S-haplotype. The factor 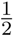 multiplying all the outcrossing male contributions is there because the probability that a single diploid female is fertilized by a particular pollen is multiplied by the total number of females *N* , and then divided by the total number of different pollen 2*N* . For the SC-SC genotype, there is also a prefactor of 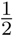 because this genotype has two types of self-pollen that can fertilize, and each of them is chosen with probability 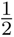 .

*C* is a normalization factor that ensures the population size remains fixed, namely that the total number of offspring equals the population size *N* . It is calculated as 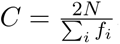, where *f_i_* is the sum of the male and female fitness contributions of S-haplotype *i*, as summarized in Table 3.

#### Neutral events

An event inflicted on an S-haplotype, be it a mutation or a gene conversion, is considered neutral if the compatibility of the S-haplotype affected with respect to the entire population, including itself, remains intact. An event can affect either an S-RNase or an SLF gene. Note that in the case of an SLF, the event is considered neutral even if the compatibilities of the affected SLF changed, but the compatibilities of the S-haplotype did not change.

